# Distinct epithelial properties and cellular responses among IPEC-J2 cell populations

**DOI:** 10.64898/2026.12.02.770699

**Authors:** Di Zhang, Xun Cao, Japhet S. Yaulen, Daisuke Takao

**Affiliations:** College of Veterinary Medicine, Huazhong Agricultural University, 1 Shizishan St, Hongshan District, Wuhan, Hubei 430070, China; Hubei Hongshan Laboratory, 1 Shizishan St, Hongshan District, Wuhan, Hubei 430070, China

**Keywords:** IPEC-J2, Intestinal epithelial cells, Epithelial barrier, Image-based phenotypic profiling, Transcriptomic analysis

## Abstract

The intestinal porcine epithelial cell line IPEC-J2 is widely used as an in vitro model of intestinal epithelial physiology, yet phenotypic variation among IPEC-J2 populations remains poorly characterized. Here, we compared a parental population (Bulk) and two derived subclones (A7 and F9). The populations exhibited distinct epithelial sheet-forming properties during prolonged culture. F9 maintained a relatively uniform monolayer, whereas Bulk developed elevated structures and A7 showed an intermediate phenotype. These differences were accompanied by distinct barrier properties, with F9 and Bulk exhibiting the lowest and highest permeability, respectively. Quantitative image-based phenotypic profiling revealed population-dependent responses to chemical perturbations. RNA sequencing further identified distinct basal transcriptional profiles, including differences in genes associated with epithelial organization and cell-cell interactions, as well as population-dependent transcriptional responses to chemical treatments. Together, these findings demonstrate phenotypic and transcriptional heterogeneity among IPEC-J2 populations derived from a common parental culture and highlight the importance of population characterization when selecting IPEC-J2 cells for intestinal epithelial research.

## Introduction

The intestinal epithelium plays essential roles in nutrient absorption and provides a physical barrier that protects the host from pathogens, toxins, and other potentially harmful substances in the intestinal lumen. These functions depend on the coordinated organization of epithelial cells into a continuous polarized sheet, in which intercellular junctions, particularly tight junctions and adherens junctions, regulate epithelial integrity and paracellular permeability (Suzuki, 2013; Odenwald and Turner, 2017; Chelakkot et al., 2018). Disruption of epithelial organization and barrier function is associated with various intestinal disorders and can be caused by environmental factors, dietary components, and microbial products. In vitro intestinal epithelial models are consequently important tools for investigating the cellular properties underlying epithelial organization, barrier regulation, and responses to external stimuli.

The intestinal porcine epithelial cell line IPEC-J2 is a non-transformed cell line originally derived from the jejunal epithelium of a neonatal, unsuckled piglet (Berschneider, 1989). Because of its porcine origin and enterocyte-like characteristics, IPEC-J2 has been widely used as an in vitro model to investigate intestinal epithelial physiology, host–microorganism interactions, and the effects of dietary and environmental factors (Brosnahan and Brown, 2012; Marks et al., 2022). Previous studies have demonstrated that IPEC-J2 cells can differentiate into polarized epithelial monolayers with functional tight junctions and barrier properties (Geens and Niewold, 2011; Zakrzewski et al., 2013; Nossol et al., 2015). However, these properties are influenced by experimental conditions, including culture medium, serum composition, and the type of culture support (Geens and Niewold, 2011; Zakrzewski et al., 2013; Bietto et al., 2026). In addition to these environmental influences, differences among cell populations maintained under the same cell line designation may also contribute to variation in epithelial characteristics. Indeed, clonally derived populations of MDCK cells have been reported to exhibit distinct morphological and functional properties (Lugovtsev et al., 2013). Such variation raises the possibility that IPEC-J2 populations derived from a common parental culture may also differ in their ability to organize and maintain epithelial sheets. This is particularly relevant because variations in epithelial morphology and barrier properties may affect the reproducibility and interpretation of experiments using IPEC-J2 as an intestinal epithelial model. Nevertheless, the extent of such population-dependent variation in IPEC-J2 cells and its relationship to their epithelial characteristics have received relatively little attention. Characterizing these differences is therefore important both for understanding the properties of IPEC-J2 cells and for their appropriate use in epithelial research.

Beyond their basal epithelial characteristics, differences among cell populations may also influence how they respond to external perturbations. Such differences may not always be readily apparent through conventional morphological examination or the analysis of individual molecular markers. Image-based phenotypic profiling provides an approach to address this limitation by extracting multiple quantitative features from microscopy images and integrating them into multidimensional representations of cellular phenotypes. This approach has been increasingly applied to characterize cellular responses to chemical and genetic perturbations, including applications in drug discovery and toxicological assessment (Caicedo et al., 2017; Lin et al., 2020; Stossi et al., 2023; Seal et al., 2025). Quantitative image-based phenotypic profiling has also been used to characterize changes in organelle morphology and examine their relationships with cellular states (Cao et al., 2026) . When combined with transcriptomic analysis, this approach can provide complementary information on cellular phenotypes and their associated molecular characteristics. Importantly, the interpretation of phenotypic responses requires consideration of the basal cellular properties of the population being examined. Thus, integrating morphological, functional, and molecular characterization with quantitative image-based phenotypic profiling provides an opportunity to investigate both intrinsic differences among epithelial cell populations and their responses to chemical perturbations.

In this study, we characterized the epithelial properties of the parental IPEC-J2 population and two derived subclones, A7 and F9. We first compared their epithelial sheet-forming properties and barrier characteristics. We then examined their morphological responses to chemical perturbations using quantitative image-based phenotypic profiling and characterized their basal transcriptional profiles by RNA sequencing. These analyses aimed to characterize population-dependent differences in epithelial organization, cellular phenotypes, and transcriptional states, and to determine how these differences relate to cellular responses to chemical perturbations.

## Results

### IPEC-J2 populations differ in their epithelial sheet-forming properties

The parental bulk IPEC-J2 cells (Bulk) and their derived subclones, A7 and F9, exhibited distinct morphological characteristics during prolonged culture. To compare their epithelial sheet-forming properties, the three cell populations were cultured and examined at different time points (Days 1, 3, 5, and 11). Although all three populations initially formed cell sheets, their morphology progressively diverged during subsequent culture. Bulk cultures developed prominent irregular and elevated structures, particularly at later time points, whereas these structures were less pronounced in A7 cultures (Fig. 1A). In contrast, F9 cultures maintained a relatively uniform and continuous monolayer throughout the observation period (Fig. 1A). These observations indicate that the three IPEC-J2 populations differ in their ability to maintain an organized epithelial sheet during prolonged culture.

**Figure 1.**
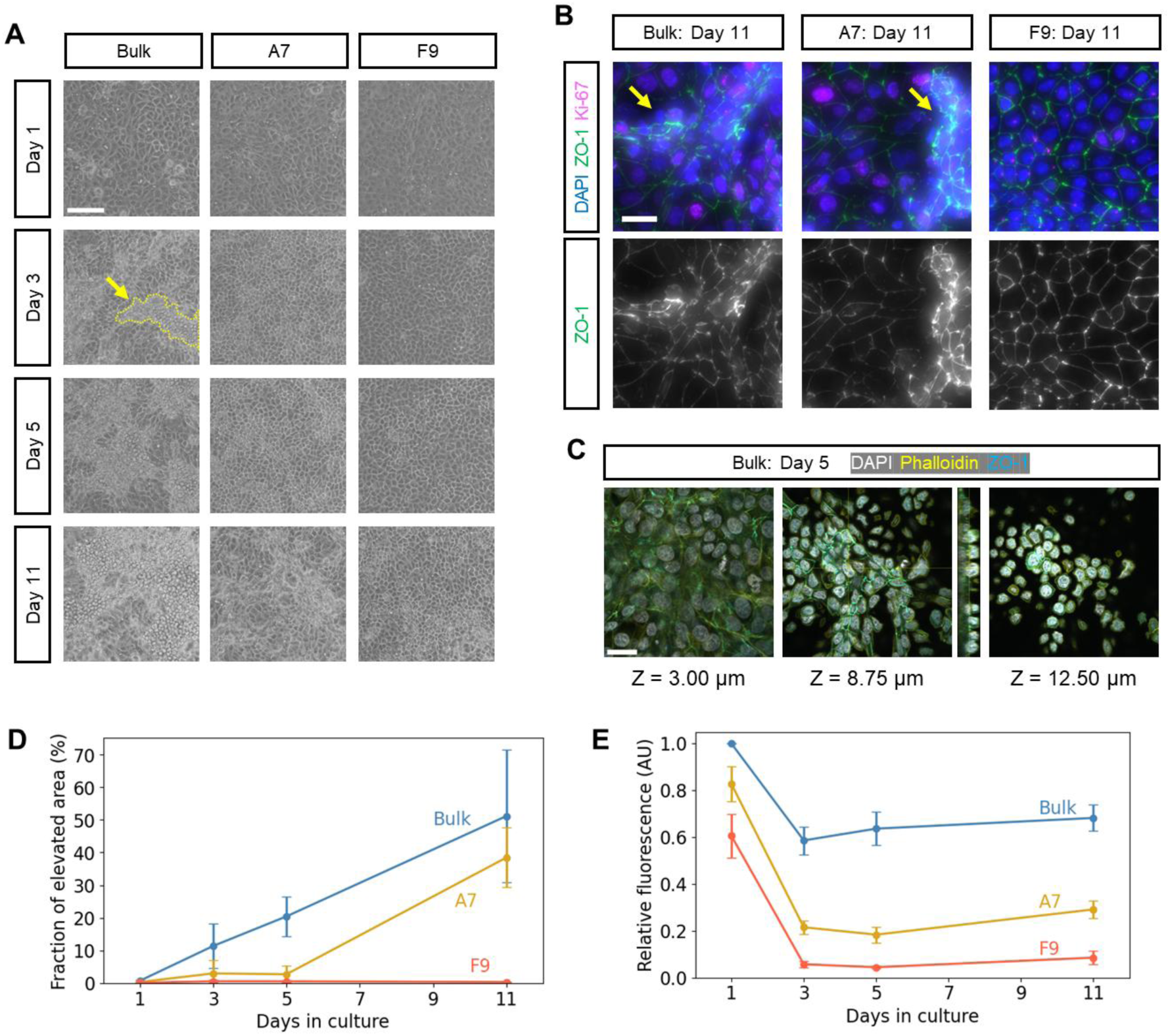
Morphological characteristics and epithelial barrier properties differ among IPEC-J2 cell populations. **(A)** Representative phase-contrast images of Bulk, A7, and F9 cell populations cultured for 1, 3, 5, and 11 days. Differences in the formation of localized elevated epithelial regions become apparent during prolonged culture. A representative elevated area is indicated by a yellow dashed line and arrow in the Bulk image on Day 3. Scale bar, 100 µm. **(B)** Representative IF images of Bulk, A7, and F9 cell populations on Day 11, showing IF for DAPI (nuclei, blue), ZO-1 (tight junctions, green), and Ki-67 (proliferating cells, magenta). Elevated areas are indicated by yellow arrows. The lower panels show ZO-1 staining alone. These are cropped images and the original full-size images are shown in Fig. S1. Scale bar, 20 µm. **(C)** Representative confocal optical sections of Bulk cells on Day 5, showing DAPI (nuclei, gray), phalloidin (F-actin, yellow), and ZO-1 (cyan) staining at the indicated z-positions. A side view is shown next to the second image. Scale bar, 20 µm. **(D)** Quantification of the area fraction occupied by elevated epithelial regions in Bulk, A7, and F9 cultures over the indicated culture period. **(E)** Measurement of epithelial sheet permeability using FITC-dextran in Bulk, A7, and F9 cell populations. FITC fluorescence was measured in the basolateral compartment following incubation with FITC-dextran for 1 h. Fluorescence intensity was normalized to the value obtained for the Bulk condition on Day 1 within each experiment. Data are presented as mean ± standard deviation from three independent experiments (D, E).

Immunofluorescence (IF) analysis further characterized the differences in epithelial organization among the three populations. ZO-1 staining revealed irregular cell boundary patterns in regions containing elevated structures (Fig. 1B and Fig. S1). Although the complex morphology of the irregular epithelial sheet structures makes quantitative analysis difficult, the proportion of Ki-67-positive cells (proliferating cells) decreased markedly in F9 cultures after Day 3, whereas relatively high signal levels were maintained in the Bulk and A7 groups (Fig. 1B and Fig. S1). Together, these observations provided a cellular-level characterization of the distinct epithelial sheet morphologies of Bulk, A7, and F9.

To characterize the three-dimensional organization of the elevated structures, we performed confocal imaging of cell sheets at different optical sections. The images revealed elevated regions extending above the surrounding epithelial sheet and exhibiting a multilayered cellular organization (Fig. 1C). This morphology differed from typical dome-like structures associated with fluid accumulation beneath a detached epithelial sheet (Lever, 1979; Yang et al., 2019) , suggesting that the elevated structures in Bulk cultures involve local alterations in the three-dimensional organization of the epithelial sheet.

We next quantified the extent of these morphological differences by measuring the area occupied by the elevated structures in each population (Fig. 1D). Bulk cultures showed the largest area fraction, followed by A7, whereas F9 showed the lowest, consistent with the morphological observations. We also compared epithelial barrier properties using a FITC-dextran permeability assay. All three populations showed decreased permeability by Day 3, followed by relatively stable levels thereafter (Fig. 1E). F9 cultures exhibited the lowest permeability, whereas Bulk cultures showed the highest, with A7 displaying an intermediate level. Thus, the differences in epithelial sheet morphology were accompanied by corresponding differences in barrier permeability. Collectively, these findings demonstrate distinct epithelial sheet-forming properties among the three IPEC-J2 populations, with F9 maintaining the most uniform monolayer morphology during prolonged culture.

### DON treatment induces morphological changes and reveals population-dependent phenotypic responses

To determine whether the differences among IPEC-J2 populations were also reflected in their responses to chemical perturbation, we first examined the effects of deoxynivalenol (DON), a mycotoxin known to disrupt epithelial barrier function. Unless otherwise specified, morphological analyses of chemically treated cultures were performed on Day 2, when the epithelial sheet structure remained relatively well preserved across all populations (Fig. S2A). Bulk, A7, and F9 cultures were treated with different concentrations of DON and subjected to IF staining for ZO-1, GM130, and phalloidin (Fig. 2A and Fig. S2B). DON induced morphological changes in all three populations, with modest concentration dependence. ZO-1 signals became fragmented, and phalloidin staining at cell boundaries became less distinct, consistent with disruption of cell-cell junction organization and the actin cytoskeleton. The Golgi apparatus, visualized by GM130 staining, also exhibited a more fragmented and dispersed distribution (Fig. 2A and Fig. S2B). These changes appeared broadly similar across the three populations, with no obvious population-dependent differences by visual inspection.

**Figure 2.**
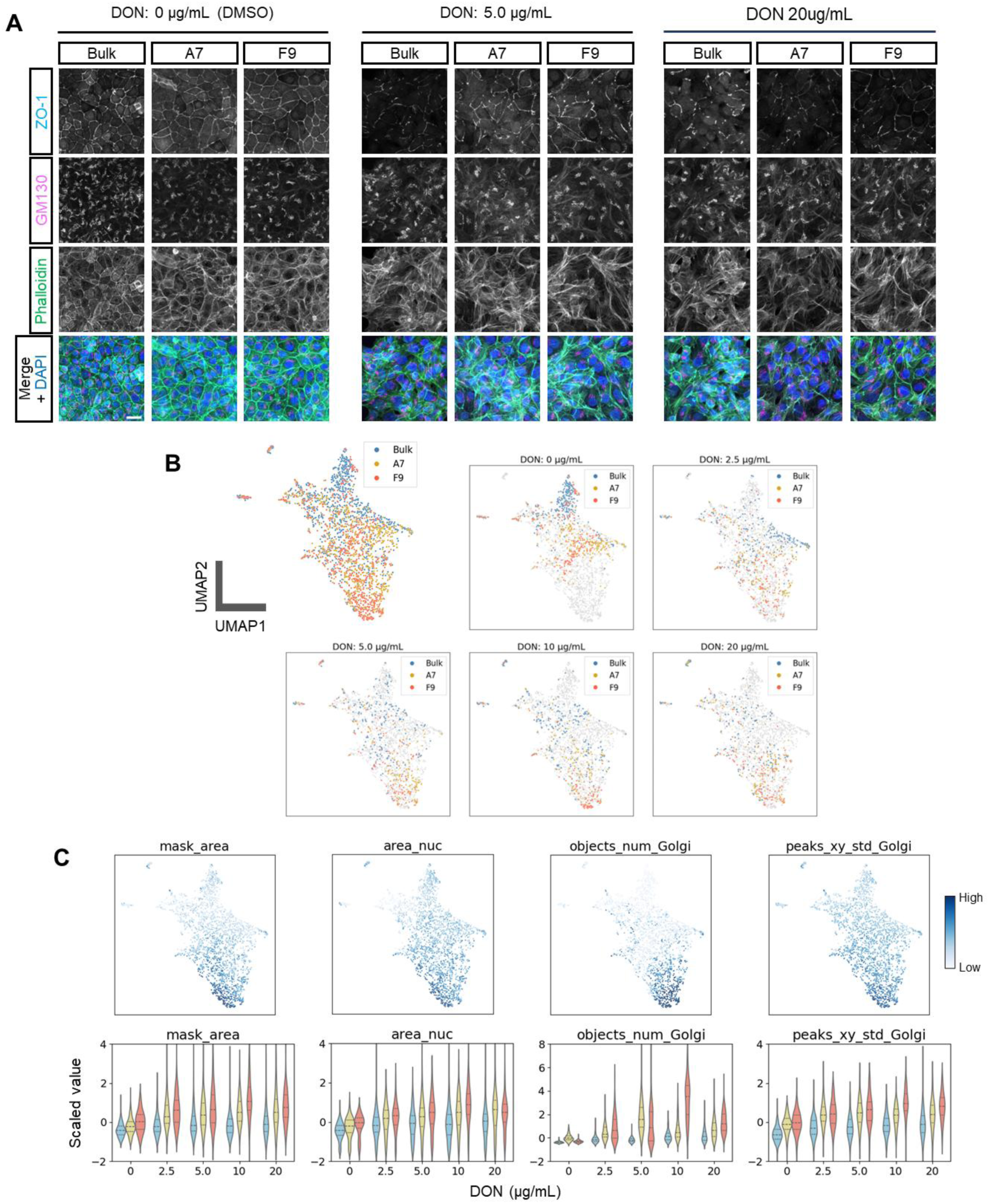
Phenotypic responses of IPEC-J2 cell populations to DON. **(A)** Representative IF images of Bulk, A7, and F9 cell populations treated with DON at the indicated concentrations. Images show ZO-1 (cyan), GM130 (Golgi, magenta), phalloidin (green), and DAPI (blue). Images for other concentrations are shown in Fig. S2. Scale bar, 20 µm. **(B)** UMAP visualization of single-cell phenotypic profiles obtained from the three cell populations under control (DMSO) and DON-treated conditions. The top left panel shows cells from all conditions, color-coded by cell population. The remaining panels show the distribution of cells at each DON concentration, with colors indicating the respective cell populations. n = 2,686 cells from a single experiment. **(C)** UMAP feature maps showing the distribution of four representative morphological features: cell area (mask_area), nuclear area (area_nuc), number of Golgi objects (objects_num_Golgi), and standard deviation of Golgi object positions (peaks_xy_std_Golgi). Color intensity indicates the relative feature values. The corresponding violin plots show the distributions of robust-scaled values for each feature across DON concentrations and cell populations. See Supplementary Dataset 1 for the full dataset.

To compare the responses more comprehensively, we performed image-based phenotypic profiling using features extracted from fluorescence microscopy images (Cao et al., 2026; Yaulen et al., 2026). The extracted features included parameters describing cell, nuclear, and Golgi morphology (Table S1). UMAP visualization of single-cell phenotypic profiles revealed concentration-dependent shifts following DON treatment in all three populations, although the distributions partially overlapped (Fig. 2B). The control populations also showed some separation, indicating differences in their basal phenotypic profiles. Thus, image-based profiling revealed both basal phenotypic differences and DON-induced changes across the three IPEC-J2 populations.

We next examined changes in individual image-derived features. Selected features standardized using robust scaling across all samples are shown as overlays on the UMAP plot or as violin plots (Fig. 2C; with the complete feature set provided in Supplementary Dataset 1). DON treatment increased cell and nuclear size (mask_area and area_nuc), as well as the number of detected Golgi objects (objects_num_Golgi) and their spatial dispersion (peaks_xy_std_Golgi). These changes were generally more pronounced in A7 and F9 than in Bulk (Fig. 2C). The basal distributions of phenotypic profiles in the control group also showed slight differences across the three cultures, consistent with the UMAP results (Fig. 2B). Together, these results indicate that while DON induced broadly similar morphological changes across the three populations, quantitative image-based phenotypic profiling revealed subtle differences in their responses.

### Effects of Wnt signaling modulators on epithelial morphology in IPEC-J2 populations

We next examined the responses of the three IPEC-J2 populations to two chemical modulators of Wnt/β-catenin signaling: the agonist SKL2001 (SKL) and the inhibitor ICG-001 (ICG). The Wnt/β-catenin pathway is involved in the regulation of epithelial development and tissue organization. Bulk, A7, and F9 cultures were treated with each compound and examined by IF for ZO-1, GM130, and phalloidin (Fig. 3A and Figs. S3 and S4). Compared with DON treatment, the effects of SKL and ICG on cell morphology were limited (Fig. 3A and Figs. S3 and S4).

**Figure 3.**
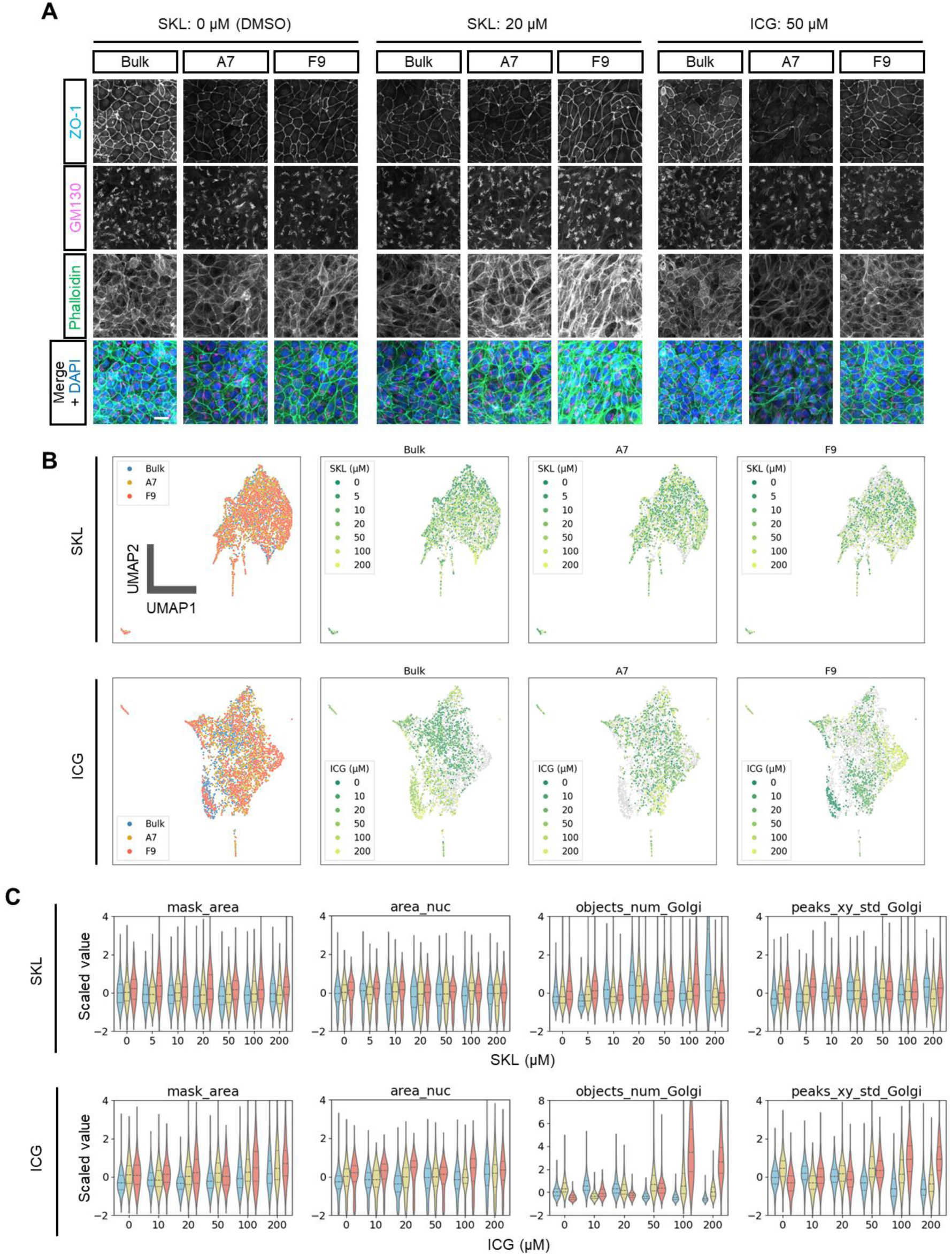
Phenotypic responses of IPEC-J2 cell populations to SKL and ICG. **(A)** Representative IF images of Bulk, A7, and F9 cell populations treated with SKL (20 µM) or ICG (50 µM), together with the DMSO-treated controls. Images show ZO-1 (cyan), GM130 (Golgi, magenta), phalloidin (green), and DAPI (blue). Images for other concentrations are shown in Figs. S3 (SKL) and S4 (ICG). Scale bar, 20 µm. **(B)** UMAP visualization of single-cell phenotypic profiles following SKL (upper panels) or ICG (lower panels) treatment. The left panels show cells from all three populations, color-coded by cell population. The remaining panels show the distribution of cells from each population across the indicated treatment concentrations. n = 5,401 and 4,674 cells for SKL and ICG, respectively, from single experiments. **(C)** UMAP feature maps and corresponding violin plots showing the distributions of four morphological features: cell area (mask_area), nuclear area (area_nuc), number of Golgi objects (objects_num_Golgi), and standard deviation of Golgi object positions (peaks_xy_std_Golgi). Robust-scaled values are shown for each cell population across the indicated concentrations of SKL (upper panels) and ICG (lower panels). See Supplementary Datasets 2 (SKL) and 3 (ICG) for the full dataset.

Image-based phenotypic profiling further revealed differences in the responses to the two compounds. SKL treatment induced little change in the distributions of the measured features. In contrast, ICG-treated cultures showed modest increases in cell and nuclear size (mask_area and area_nuc) and Golgi dispersion-related features (objects_num_Golgi and peaks_xy_std_Golgi), particularly in F9 (Fig. 3B, C). Analysis of the control groups also revealed differences in basal phenotypic profiles among the three populations. Cell and nuclear size tended to be greatest in F9, followed by A7 and Bulk, whereas no consistent population-dependent trend was apparent for Golgi-related features (Fig. 3B, C). The complete set of features is provided in Supplementary Datasets 2 and 3. Collectively, these results indicate that the three IPEC-J2 populations exhibit distinct basal phenotypic profiles and modest, compound-dependent changes in response to Wnt signaling modulators.

### Transcriptomic profiling reveals distinct gene expression signatures associated with IPEC-J2 populations

To further characterize the differences among the three IPEC-J2 populations, we performed RNA sequencing (RNA-seq) using control and chemically treated cultures. RNA samples were collected on Day 2 of culture, before the prominent differences in epithelial sheet morphology observed during prolonged culture became apparent. Principal component analysis (PCA) was performed to examine the overall relationships among samples across the three populations and treatment conditions (Fig. 4A). The PCA revealed variation in global gene expression profiles associated with both population identity and chemical treatment. These results indicate that differences in transcriptomic profiles were already present among the three populations at an early stage of culture, before their distinct epithelial sheet morphologies became apparent.

**Figure 4.**
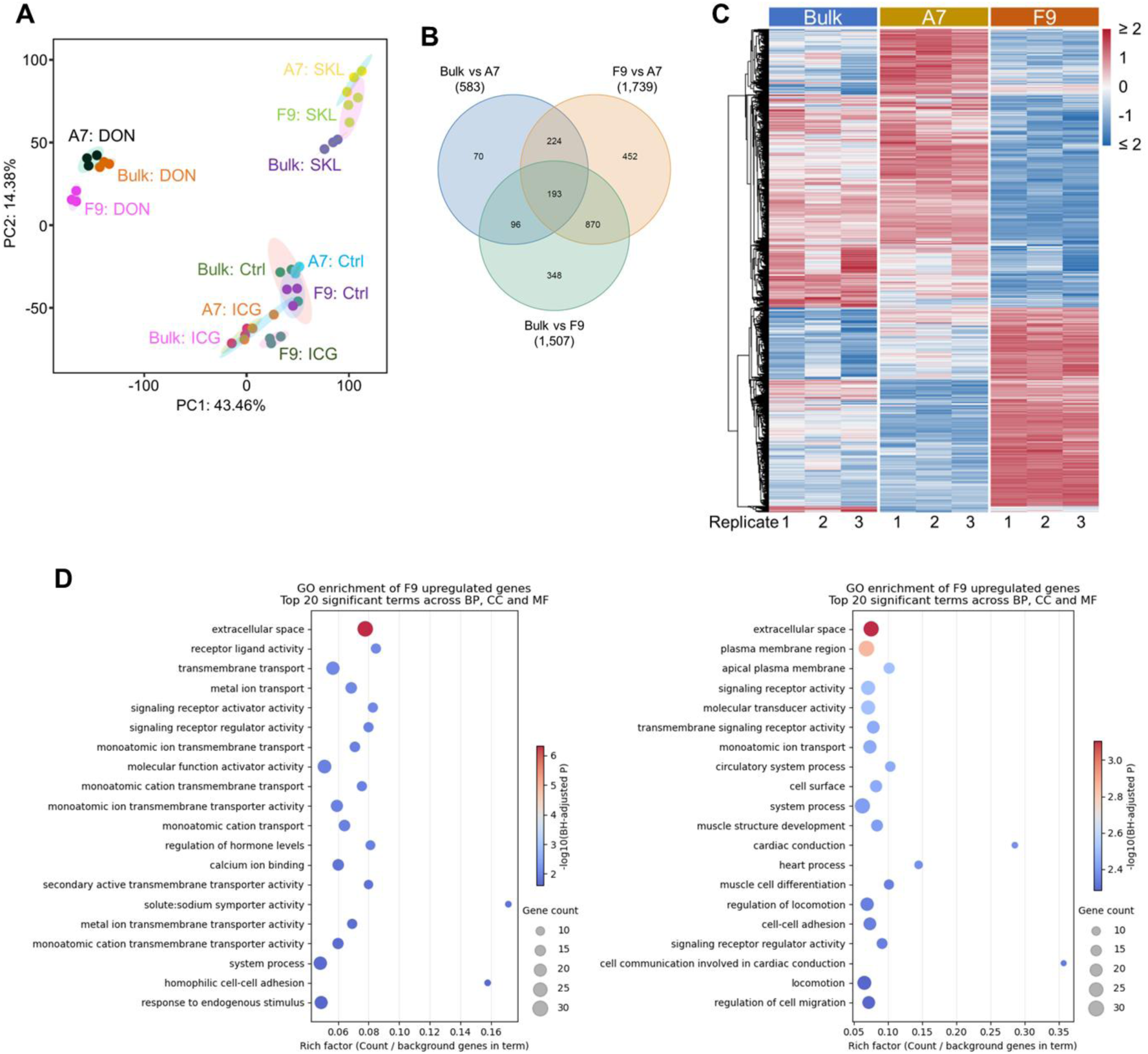
Transcriptomic differences among IPEC-J2 cell populations and functional enrichment of genes associated with the F9 phenotype. **(A)** PCA of RNA-seq samples from Bulk, A7, and F9 cell populations under control and drug-treated conditions. Samples are colored according to cell population and treatment condition. The results of three replicate experiments for each category are all displayed. The percentages of variance explained by each principal component are indicated on the axes. **(B)** Venn diagram showing the overlap of 2,253 DEGs identified in pairwise comparisons among Bulk, A7, and F9 cell populations under control conditions. The numbers of DEGs identified in each comparison and their overlaps are indicated. **(C)** Heatmap showing the expression profiles of DEGs among Bulk, A7, and F9 cell populations under control conditions. Each column represents an individual biological replicate (three replicates for each category). Gene expression values are displayed as row-wise Z-scores. **(D)** GO enrichment analysis of genes associated with the F9 expression profile. Enriched GO terms are shown separately for genes upregulated (left) and downregulated (right) in F9 relative to the other cell populations. The top 20 significantly enriched terms are displayed. Dot size represents gene count, and dot color indicates the adjusted P value. RNA-seq was performed using samples collected two days after seeding (n = 3 biological replicates per condition).

We first examined basal transcriptomic differences among the three populations by comparing RNA-seq data from control cultures. Across the three pairwise comparisons, a total of 2,253 unique differentially expressed genes (DEGs) were identified (Fig. 4B). The overlap among the DEGs in the Bulk–A7, Bulk–F9, and A7–F9 comparisons revealed both shared and population-specific differences in gene expression. Hierarchical clustering and heatmap visualization further revealed distinct expression patterns among the three populations, highlighting groups of genes with relatively higher or lower expression in each population (Fig. 4C). These analyses demonstrate that the three populations have distinct basal gene expression profiles and provide a molecular basis for further examining their different epithelial properties.

We then focused on F9 to identify transcriptional characteristics potentially associated with its relatively uniform monolayer-forming phenotype. Genes differentially expressed between F9 and Bulk, as well as between F9 and A7, were compared to identify genes that showed consistent changes in expression in F9 relative to both populations (Fig. 4D). Gene ontology (GO) enrichment analysis of the upregulated genes identified categories related to homophilic cell-cell adhesion and microvillus organization, whereas the downregulated genes were enriched in categories associated with cell-cell adhesion, regulation of cell migration, and epithelial tube formation. Representative genes contributing to these enriched categories included CDHR2 and PCDH20 among the upregulated genes and DSC2 and DSC3 among the downregulated genes in F9. These results indicate that the relatively uniform monolayer-forming phenotype of F9 is accompanied by distinct expression patterns of genes associated with epithelial cell interactions and organization. However, the specific contributions of these transcriptional differences to epithelial sheet formation remain unclear.

Finally, to examine population-dependent transcriptional responses to chemical treatments, we compared treatment-responsive DEGs following DON, SKL, and ICG treatment within each population (Fig. S5). The numbers and overlap of these DEGs varied among the three populations and treatment conditions. F9 showed relatively large numbers of population-specific DEGs following DON and SKL treatment, whereas Bulk showed the largest number following ICG treatment. Hierarchical clustering of the combined DEG sets further illustrated differences in expression patterns across populations and treatment conditions (Fig. S5B, D, F). These findings suggest that the three IPEC-J2 populations exhibit distinct transcriptional responses to chemical perturbations.

## Discussion

In this study, we demonstrated that cell populations derived from a common parental IPEC-J2 culture exhibit distinct epithelial sheet-forming properties, accompanied by differences in barrier function, single-cell phenotypic profiles, and transcriptional states (Figs. 1–4). These findings indicate that substantial phenotypic variation can exist among populations of an established epithelial cell line, even when they are maintained under the same culture conditions. Importantly, the differences were evident not only in the overall morphology of epithelial sheets but also in their functional properties and responses to chemical perturbations.

An interesting feature of Bulk cultures was the formation of elevated structures with a multilayered cellular organization. Although dome-like structures can arise in epithelial cultures as a consequence of cell sheet detachment from the underlying substrate (Lever, 1979; Yang et al., 2019), our confocal observations indicated that the structures examined in this study had a multilayered organization (Fig. 1C). Thus, these structures appear to involve local changes in the three-dimensional organization of the epithelial sheet rather than simply reflecting differences in its two-dimensional appearance. Previous studies have established that IPEC-J2 cells can form functional epithelial barriers and that their permeability and tight junction properties are strongly influenced by culture conditions (Geens and Niewold, 2011; Zakrzewski et al., 2013; Bietto et al., 2026). Clonally derived populations of MDCK cells have also been shown to exhibit distinct morphological and functional properties (Lugovtsev et al., 2013). Our findings extend these observations by demonstrating that epithelial sheet organization and barrier properties can differ among populations derived from the same parental cell culture. In particular, F9 maintained a relatively uniform monolayer and exhibited lower permeability than Bulk and A7. This association between epithelial organization and barrier function highlights the importance of considering both structural and functional characteristics when evaluating epithelial cell populations. It also suggests that F9 may be useful for experimental applications requiring a relatively uniform epithelial monolayer.

In addition to their differences under basal conditions, the three IPEC-J2 populations exhibited distinct phenotypic profiles following chemical perturbation. Previous studies using IPEC-J2 cells have demonstrated that DON exposure can impair epithelial integrity, alter the expression or localization of tight junction proteins, and increase paracellular permeability (Diesing et al., 2011; Li et al., 2021). Consistently, DON treatment in our study disrupted ZO-1 organization and altered the actin cytoskeleton in all three populations (Fig. 2A and Fig. S2B). Although these changes appeared broadly similar based on conventional IF observations, image-based phenotypic profiling revealed differences in the distributions of cellular features among the populations. In particular, changes in cell and nuclear size, as well as Golgi-related features, were detected following DON treatment, with population-dependent differences in their distributions (Fig. 2C). These findings demonstrate that quantitative image-based phenotypic profiling can capture differences in cellular responses that may not be readily distinguished by conventional morphological observations. By integrating multiple cellular features, this approach provides a means of characterizing not only basal phenotypic differences but also population-dependent responses to chemical perturbations.

Compared with DON treatment, the Wnt signaling modulators SKL and ICG produced relatively modest morphological changes in the three IPEC-J2 populations (Fig. 3A and Figs. S3 and S4). Image-based phenotypic profiling detected little change following SKL treatment, whereas ICG treatment was associated with modest differences in cell and nuclear size and Golgi-related features, particularly in F9 (Fig. 3B and C). These observations further indicate that the phenotypic responses of epithelial cell populations can vary depending on both the perturbation and the population examined. However, because the morphological effects of these compounds were relatively limited and Wnt/β-catenin pathway activity was not directly examined, the present results do not establish a functional relationship between Wnt signaling and the differences in epithelial sheet formation among the populations. More broadly, these results emphasize that responses to chemical perturbations should be interpreted in the context of the basal properties of the cell population being examined.

RNA-seq analysis further revealed distinct basal transcriptional profiles among the three IPEC-J2 populations (Fig. 4A–C). These differences were already apparent at Day 2, before the prominent abnormalities in epithelial sheet morphology observed during prolonged culture became evident. Thus, the transcriptional differences cannot be explained solely as secondary consequences of the morphological changes observed at later time points and may instead reflect distinct cellular states among the populations. Among the genes differentially expressed in F9, CDHR2 and PCDH20 are of particular interest because of their reported roles in intestinal epithelial organization. CDHR2 (also known as PCDH24) contributes to the organization of microvilli through intermicrovillar adhesion and has also been implicated in maintaining epithelial junctional integrity (Crawley et al., 2014; Cencer et al., 2024). Similarly, PCDH20 has been reported to contribute to intestinal epithelial barrier maintenance by regulating epithelial junctional organization (Huang et al., 2023) . These expression differences suggest that genes involved in apical surface organization and cell-cell interactions may be associated with the relatively uniform monolayer-forming phenotype of F9. However, the concurrent downregulation of desmosomal cadherins, including DSC2, indicates that the transcriptional differences do not represent a uniform increase in the expression of adhesion-related molecules. Indeed, DSC2 has been shown to contribute to intestinal epithelial barrier integrity and mucosal repair (Flemming et al., 2020; Raya-Sandino et al., 2021). Therefore, the observed transcriptional profiles may reflect differences in the regulation of multiple epithelial organization and adhesion systems rather than a simple enhancement of cell-cell adhesion. Importantly, these associations do not establish whether the identified genes directly contribute to the differences in epithelial sheet formation or instead represent features of broader differences in cellular states. The functional significance of the transcriptional responses to chemical treatments (Fig. S5) also remains to be determined. Further functional studies will be required to clarify the contributions of individual genes and pathways to the observed phenotypic differences.

Recent work has demonstrated that epithelial stratification can arise through localized cell delamination events driven by geometric and mechanical instabilities associated with cell-cell interactions (Fukamachi et al., 2026) . Although the mechanisms underlying the differences in epithelial sheet organization among our IPEC-J2 populations remain unclear, these findings provide a broader context for considering how variations in cellular properties may influence epithelial organization. In particular, differences in cell-cell interactions, cell-substrate relationships, and the regulation of epithelial architecture may contribute to the distinct sheet-forming properties observed among the populations.

The combination of morphological analysis, functional barrier measurements, and transcriptional profiling used in the present study provides a framework for characterizing such differences at multiple levels. However, direct investigation of the mechanical properties and cellular behaviors underlying epithelial sheet formation will be necessary to determine the mechanisms responsible for these population-dependent phenotypes.

Several limitations of this study should be considered. First, the analysis was restricted to the parental Bulk population and two derived subclones. Therefore, the extent to which the observed differences represent the broader phenotypic diversity of IPEC-J2 cells remains to be determined. Characterization of additional populations would help establish the extent of this variation. Second, although image-based phenotypic profiling and RNA-seq identified differences among the three populations, the present study did not establish causal relationships between specific molecular changes and epithelial sheet organization. The functional contributions of genes associated with epithelial organization and cell-cell interactions remain to be investigated. Third, although F9 exhibited relatively uniform monolayer morphology and lower permeability, its phenotypic responses to chemical perturbations were not identical to those of Bulk and A7. Thus, no single population should necessarily be considered optimal for all experimental applications. Instead, the properties of individual populations should be evaluated in relation to the biological questions being addressed.

In conclusion, this study demonstrates that populations derived from a common parental epithelial cell culture can exhibit distinct epithelial sheet-forming properties, barrier functions, single-cell phenotypic profiles, and transcriptional states. By integrating morphological and functional characterization with quantitative image-based phenotypic profiling and transcriptomic analysis, we show that differences among epithelial cell populations extend beyond their basal appearance and can also influence their responses to chemical perturbations. These findings highlight the importance of considering population-dependent cellular properties when using established epithelial cell lines as experimental models. More broadly, the integrated approach presented here provides a basis for characterizing phenotypic variation among cultured cell populations and for evaluating their suitability for specific experimental applications.

## Data and Code Availability

The datasets (Supplementary Datasets 1–3), original image data, cell profile data, analysis code, and RNA-seq analysis results have been deposited in Science Data Bank (ScienceDB) and are available at https://doi.org/10.57760/sciencedb.01cnu. The raw RNA-seq data and processed gene expression count matrix have been deposited in the Gene Expression Omnibus (GEO) under accession number GSE355778.

## Acknowledgements

We gratefully acknowledge Shuhong Zhao and members of their research group for support and insightful discussions; Xianghua Yan (Huazhong Agricultural University) for providing the IPEC-J2 cells used in this study; and members of the Takao lab for technical support and discussions. Fluorescence microscopy was performed at the Public Instrument Center of the College of Animal Science & Technology and College of Veterinary Medicine at Huazhong Agricultural University.

We used ChatGPT (OpenAI) to assist with English language editing and improving the clarity and readability of the manuscript. The authors reviewed all suggested changes and take full responsibility for the final content.

This work was supported by grants from the National Key Research and Development Program of China (2023YFD1300200) and the National Natural Science Foundation of China (32350610255; 32341051). J.S. Yaulen was supported by China Scholarship Council.

## Author Contributions

Conceptualization, D. Zhang, X. Cao, and D. Takao; Data curation, all authors; Formal analysis, all authors; Funding acquisition, D. Takao; Investigation, all authors; Methodology, D. Takao; Project administration, D. Takao; Resources, all authors; Software, all authors; Supervision, D. Takao; Validation, all authors; Visualization, all authors; Writing – original draft, D. Takao; Writing – review & editing, all authors.

## Materials and Methods

### Antibodies

The following primary antibodies were used for immunofluorescence: ZO-1 (1:1000, rabbit polyclonal, Thermo Fisher Scientific, 61-7300), ZO-1 (1:500, mouse monoclonal, clone ZO1-1A12, Thermo Fisher Scientific, 33-9100), Ki-67 (1:500, rabbit polyclonal, Proteintech, 27309-1-AP), and GM130 (1:500, mouse monoclonal, clone 35, BD Biosciences, 610822). Secondary antibodies conjugated with Alexa Fluor 568 or 647 (goat polyclonal, Thermo Fisher Scientific; A-11004, A-11011, A-21235, A-21244) were used at 1:500.

### Chemicals and reagents

The following reagents were used in cell culture or treatment: DAPI (400 ng/mL; Sigma-Aldrich, D8417) and Alexa Fluor 488-conjugated phalloidin (1:800; Thermo Fisher Scientific, A12379) for immunofluorescence staining; Fluorescein isothiocyanate (FITC)-dextran (1 mg/mL, average molecular weight 4,000, Merck, 46944) for FITC-dextran permeability assay; DON (Aladdin Scientific, B135944), SKL2001 (MCE, HY-101085), and ICG-001(MCE, HY-14428) for chemical treatments.

### Cell culture and establishment of IPEC-J2 subclones

IPEC-J2 cells were obtained from Xianghua Yan (Huazhong Agricultural University) and maintained in DMEM/F12 supplemented with 10% fetal bovine serum (FBS) and 1% penicillin-streptomycin. Cells were cultured at 37°C in a humidified atmosphere containing 5% CO_2_. For epithelial sheet-formation, cells were seeded at a density of 3 × 10^5^ cells/cm^2^ in 12-well plates with polyethylene terephthalate (PET) membrane inserts (pore size 0.4 µm, Guangzhou Jet Bio-Filtration, TCS016012). The original IPEC-J2 cell population used in this study is referred to as Bulk.

Two subclones, designated A7 and F9, were isolated from the Bulk population by limiting dilution. Briefly, cells were diluted into 96-well plates at 0.5 cells/well. The resulting cell populations were expanded and maintained under the same culture conditions. Cell populations were selected based on the morphology of the cell sheets. Cells within passages 3–20 were used for the experiments described in this study.

### Immunofluorescence

Immunofluorescence was performed as previously described (Cao et al., 2026). Cells were fixed with 4% paraformaldehyde (PFA) in phosphate-buffered saline (PBS) for 10 min at room temperature. After washing with PBS, cells were permeabilized with 0.1% Triton X-100 for 10 min and blocked with the blocking solution (0.1% Triton X-100 and 1% BSA in PBS) for 25 min. Samples were incubated with primary antibodies in the blocking solution for 1 h at room temperature. After washing with PBS, samples were incubated with the corresponding fluorescently labeled secondary antibodies for 1 h at room temperature. F-actin and nuclei were counterstained with fluorescently labeled phalloidin and DAPI, respectively. The membrane inserts with cells attached were cut out with a knife and mounted onto coverslips with ProlongGold (Thermo Fisher Scientific, P36930).

### Microscopy

Phase-contrast images were acquired using a phase-contrast microscope (Ningbo Sunny Instruments, SOPTOP XD) equipped with a 10x objective (PLN10X, NA 0.25). Fluorescence images in Fig. 1B and Supplementary Fig. S1 were acquired using a widefield fluorescence microscope (Evident, APEXVIEW APX100) equipped with a 20x objective (UPLXAPO 20x, NA 0.8), with a voxel size of 0.3250 × 0.3250 × 1.0 µm^3^. Fluorescence images in the other figures were acquired using a confocal laser scanning microscope (Nikon, AXR NSPARC) equipped with a 100x oil-immersion objective (Apo TIRF 100x Oil DIC N2), with a voxel size of 0.1140 × 0.1140 × 0.5 µm^3^. Raw images were converted to TIFF format using Fiji (Schindelin et al., 2012). Three-dimensional organization was evaluated by examining optical sections at different depths and reconstructing the Z-stack images using Fiji. The cellular organization of elevated regions was examined by comparing their nuclear distribution and cellular arrangement with those of the surrounding epithelial sheet.

### Quantification of elevated epithelial structures

The area occupied by elevated epithelial structures was quantified from phase-contrast images. For each image, the area occupied by elevated regions was measured using Fiji. Elevated regions were manually identified based on their distinct appearance in phase-contrast images relative to the surrounding flat epithelial sheet. The proportion of the area occupied by these structures was calculated as follows:

Percentage of elevated structures = (Area of elevated structures / Total image area) × 100.

One randomly selected image was analyzed from each of three independent experiments for each cell population. The resulting values were used to compare the extent of elevated structures among Bulk, A7, and F9 cultures.

### FITC-dextran permeability assay

Epithelial barrier function was evaluated using a fluorescein isothiocyanate (FITC)-dextran permeability assay. Cells were seeded onto membrane inserts at a density of 3 × 10^5^ cells/cm^2^ and cultured for the indicated periods. FITC-dextran (molecular weight 4 kDa) was added to the apical compartment at a final concentration of 1 mg/mL. Fluorescence in the basolateral compartment was measured using a fluorescence plate reader (Tecan, SPARK) at excitation and emission wavelengths of 485 and 535 nm, respectively, before and after incubation for 1 h at 37°C. The fluorescence intensity after incubation was normalized to the corresponding pre-incubation value to calculate the fold increase in fluorescence over 1 h. The resulting values were further normalized to those of Bulk cultures on Day 1 within each independent experiment. The normalized values were used to compare epithelial barrier properties among the three IPEC-J2 populations.

### Chemical treatments

To examine the morphological responses of the three IPEC-J2 populations to chemical perturbations, cells were seeded at a density of 3 × 10^5^ cells/cm^2^ on membrane inserts and cultured for 1 day before treatment. For DON treatment, cells were exposed to different concentrations of DON dissolved in DMSO. DMSO-treated cells served as vehicle controls. To modulate Wnt/β-catenin signaling, cells were treated with the pathway agonist SKL2001 (SKL) or the inhibitor ICG-001 (ICG). DMSO-treated cells served as vehicle controls.

### Image-based single-cell phenotypic profiling

To quantitatively characterize cellular responses to chemical treatments, fluorescence microscopy images were subjected to image-based single-cell phenotypic profiling, using our Python-based workflow (Cao et al., 2026; Yaulen et al., 2026) . For each segmented cell, quantitative morphological features were extracted. These features included cell area (mask_area), nuclear area (area_nuc), the number of detected Golgi objects (objects_num_Golgi), and the spatial dispersion of Golgi signal distributions (peaks_xy_std_Golgi), together with other morphological descriptors. The complete list of extracted features is provided in Table S1. The resulting single-cell feature tables were used for subsequent multivariate analysis.

Image-derived features were scaled across all samples using the RobustScaler implementation in scikit-learn. Uniform Manifold Approximation and Projection (UMAP) was applied to visualize the distribution of single-cell phenotypic profiles in a reduced-dimensional space. The resulting UMAP coordinates were used to visualize the distributions of cellular phenotypes across cell populations and treatment conditions. Selected standardized features were also projected onto the UMAP plots to examine their spatial distributions. In addition, violin plots were generated to compare the distributions of individual features among the experimental groups.

The complete feature datasets and corresponding analysis results are provided in Supplementary Datasets 1–3.

### RNA extraction and RNA sequencing

To characterize the transcriptional differences among Bulk, A7, and F9, RNA sequencing (RNA-seq) was performed using control and drug-treated cultures (5 µg/mL for DON, 20 µM for SKL, and 50 µM for ICG). Cells were seeded and cultured under the same conditions as those used for the drug-treatment experiments. On Day 2 of culture, cells were harvested and lysed in TRIzol Reagent (Thermo Fisher Scientific, 15596026). The TRIzol lysates were submitted to Wuhan Yingzi Gene Technology (Wuhan, China) for RNA extraction, quality assessment, library preparation, sequencing, and bioinformatics analysis.

RNA concentration was measured using a Qubit Fluorometer (Thermo Fisher Scientific), and RNA quality and integrity were assessed by agarose gel electrophoresis and using an Agilent 5400 Fragment Analyzer (Agilent Technologies, 5400). Samples with total RNA amounts greater than 0.2 μg and RNA integrity number (RIN) values greater than 4.0 were used for library preparation. RNA-seq libraries were prepared using the Fast RNA-seq Lib Prep Kit V2 (ABclonal, RK20306) according to the manufacturer’s protocol. Sequencing was performed on a DNBSEQ-T7 platform (MGI Tech, DNBSEQ-T7) to generate 150-bp paired-end reads.

Raw sequencing data were processed using fastp (v0.23.2) to remove adapter sequences and low-quality reads. The resulting reads were aligned to the Sus scrofa reference genome (assembly Sscrofa11.1, GCF_000003025.6) using HISAT2 (v2.2.1). Gene-level read counts were generated using featureCounts (v2.0.3) and provided for subsequent differential gene expression analysis.

Three independent biological replicates were included for each experimental condition.

### Principal component analysis

Gene expression profiles were analyzed using the raw gene count matrix. Principal component analysis (PCA) was performed to evaluate the overall variation in gene expression among the three IPEC-J2 populations and the different treatment conditions. Prior to PCA, the count data were normalized and transformed using the edgeR log_2_ counts-per-million (log-CPM) transformation with a prior count of 4. PCA was performed using the prcomp function in R through iDEP 2.50, and the first two principal components were used for visualization.

### Differential gene expression analysis

Differentially expressed genes (DEGs) were identified using DESeq2 (version 1.48.2). Pairwise comparisons were performed among Bulk, A7, and F9 under control conditions to characterize basal transcriptional differences. For the analysis of F9-associated expression profiles, genes differentially expressed between F9 and Bulk were compared with those differentially expressed between F9 and A7. Genes consistently upregulated in F9 relative to both Bulk and A7, as well as genes consistently downregulated in F9 relative to both populations, were selected for subsequent analyses.

DEGs were defined using an adjusted P value threshold of 0.05 (adjusted P < 0.05) and an absolute log_2_ fold-change threshold of 1 (|log_2_FC| ≥ 1). The overlap among DEG sets was visualized using Venn diagrams. Heatmaps were generated using R (version 4.6.2) after log-CPM transformation and standardization of gene expression values. Hierarchical clustering was performed using Euclidean distance as the distance metric and average linkage as the linkage method.

### Gene ontology enrichment analysis

Gene ontology (GO) enrichment analysis was performed to characterize the biological functions associated with genes showing consistent expression changes in F9 relative to both Bulk and A7. Upregulated and downregulated gene sets were analyzed separately. GO enrichment analysis was performed using clusterProfiler (version 4.20.3), with gene annotations for Sus scrofa obtained from the Bioconductor package org.Ss.eg.db (version 3.23.0). Enriched biological process categories were identified using an adjusted P value threshold of 0.05 (Benjamini–Hochberg-adjusted P < 0.05). The genes contributing to selected enriched categories were further examined to identify representative genes associated with epithelial cell interactions and organization.

### Analysis of treatment-responsive genes

To examine transcriptional responses to chemical treatments, DEGs were identified by comparing each drug-treated group with its corresponding vehicle control within each IPEC-J2 population. Separate analyses were performed for DON, SKL, and ICG treatments. The numbers and overlap of treatment-responsive genes were compared among Bulk, A7, and F9. Heatmaps were generated to visualize the expression patterns of the combined DEG sets across the different cell populations and treatment conditions. Venn diagrams were used to illustrate the overlap and population-specific distribution of treatment-responsive genes.

**Supplementary Materials**

**Supplementary figures: Figures S1–S5**

Supplementary figures.

**Table S1. List of morphological features extracted for image-based single-cell phenotypic profiling.**

This table lists the names and detailed descriptions of all features used in our cell phenotype profiling pipeline.

**Supplementary Datasets 1–3**

The complete feature set of image-based phenotypic profiling shown in Figs 2B, C and 3B, C. Available at ScienceDB: https://doi.org/10.57760/sciencedb.01cnu.

