## Supplementary figures for "Distinct epithelial properties and cellular responses among IPEC-J2 cell populations"

* Correspondence: dtakao@mail.hzau.edu.cn


- **Supplementary Figures: Figures S1–S5**

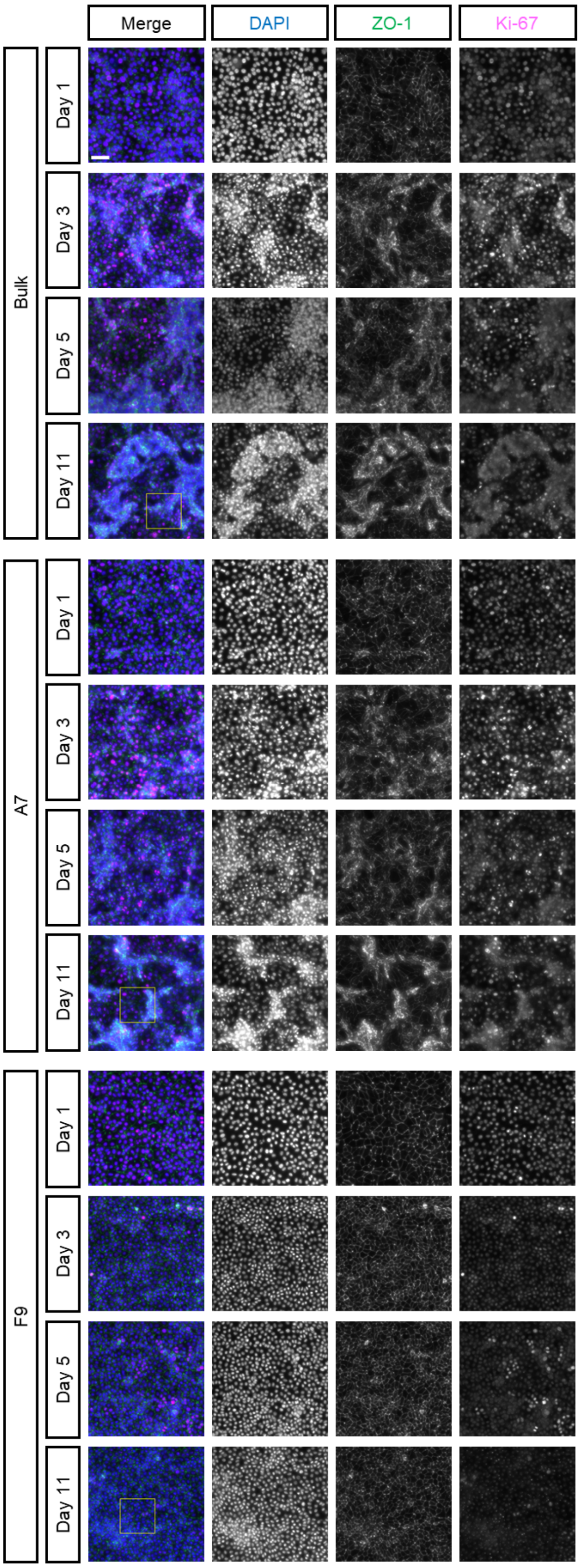

Merge
DAPI
ZO-1
Ki-67
Bulk
Day 1
Day 3
Day 5
Day 11
A7
Day 1
Day 3
Day 5
Day 11
F9
Day 1
Day 3
Day 5
Day 11

**Figure S1. Time-course immunofluorescence analysis of ZO-1 and Ki-67 in IPEC-J2 cell populations.**

Representative immunofluorescence images of Bulk, A7, and F9 cell populations cultured for 1, 3, 5, and 11 days. Images show DAPI (nuclei, blue), ZO-1 (tight junctions, green), and Ki-67 (proliferating cells, magenta), together with the individual fluorescence channels. Yellow squares indicate the regions shown in the corresponding images in Fig. 1B. Scale bar: 50 µm.

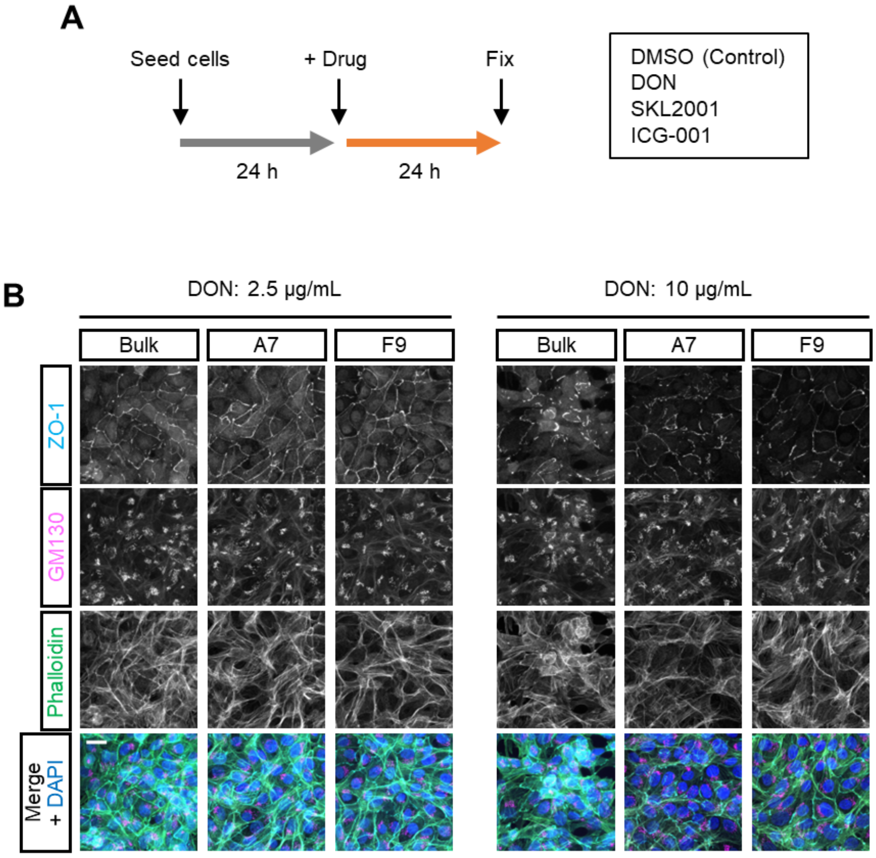



**Figure S2. Experimental design and additional DON treatment conditions.**

**(A)** Schematic representation of the experimental procedure. Cells were seeded and cultured for 24 h before treatment with DMSO (control), DON, SKL2001, or ICG-001 for 24 h, followed by fixation.

**(B)** Representative immunofluorescence images of Bulk, A7, and F9 cell populations treated with DON at 2.5 or 10 µg/mL. Images show ZO-1 (cyan), GM130 (Golgi, magenta), phalloidin (green), and DAPI (blue). Scale bar, 20 µm.

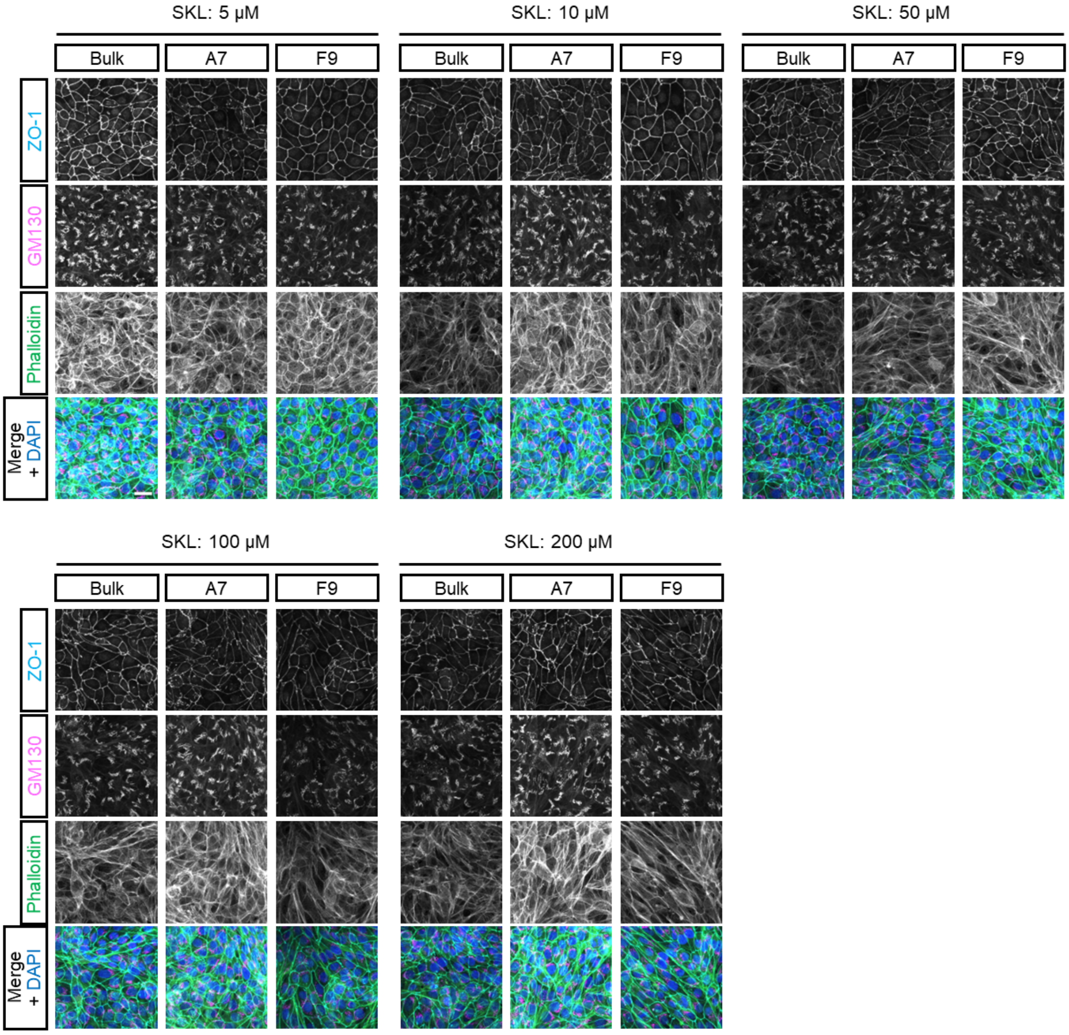


**Figure S3. Immunofluorescence analysis of IPEC-J2 cell populations treated with different concentrations of SKL2001.**

Representative immunofluorescence images of Bulk, A7, and F9 cell populations treated with SKL2001 at the indicated concentrations. Images show ZO-1 (cyan), GM130 (Golgi, magenta), phalloidin (green), and DAPI (blue). Scale bar, 20 µm.

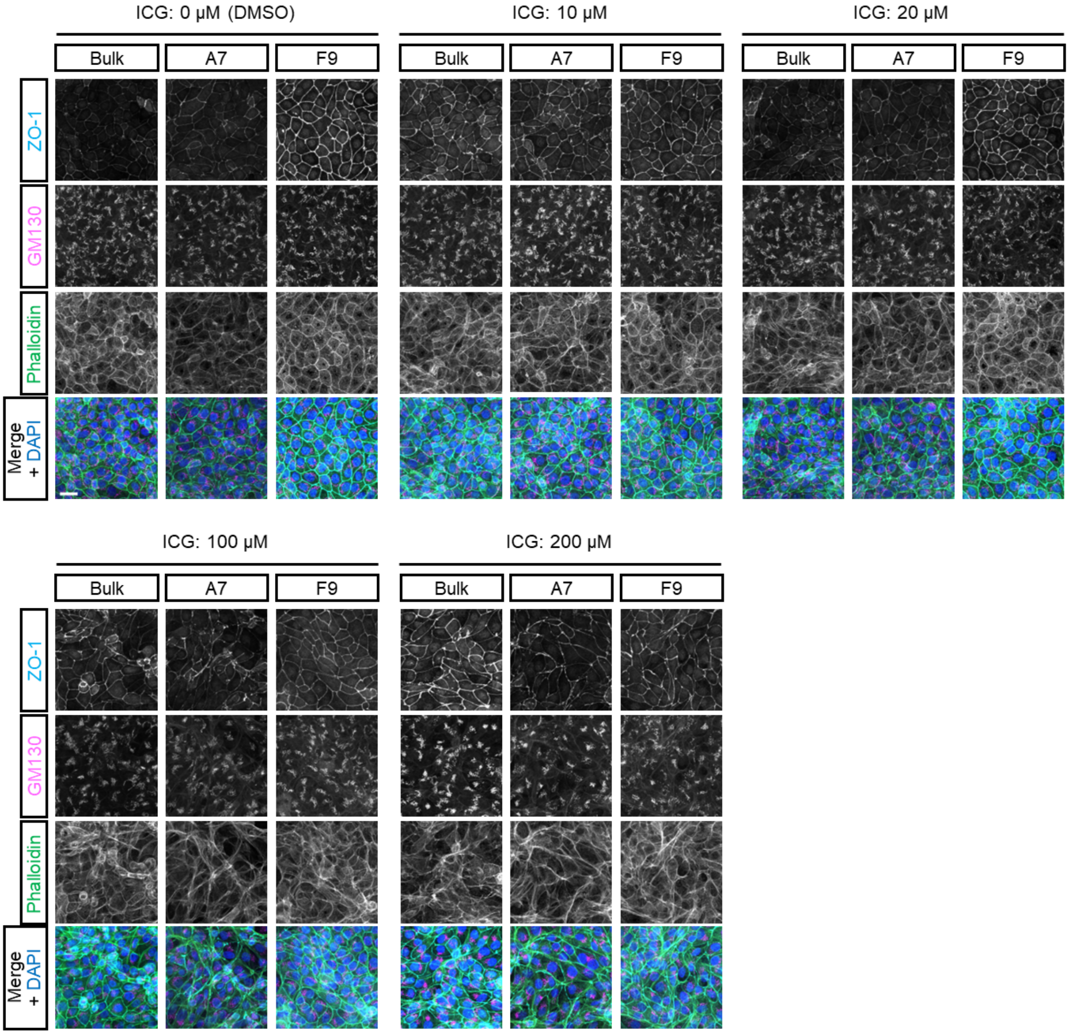



**Figure S4. Immunofluorescence analysis of IPEC-J2 cell populations treated with different concentrations of ICG-001.**

Representative immunofluorescence images of Bulk, A7, and F9 cell populations treated with ICG-001 at the indicated concentrations. Images show ZO-1 (cyan), GM130 (Golgi, magenta), phalloidin (green), and DAPI (blue). Scale bar, 20 µm.

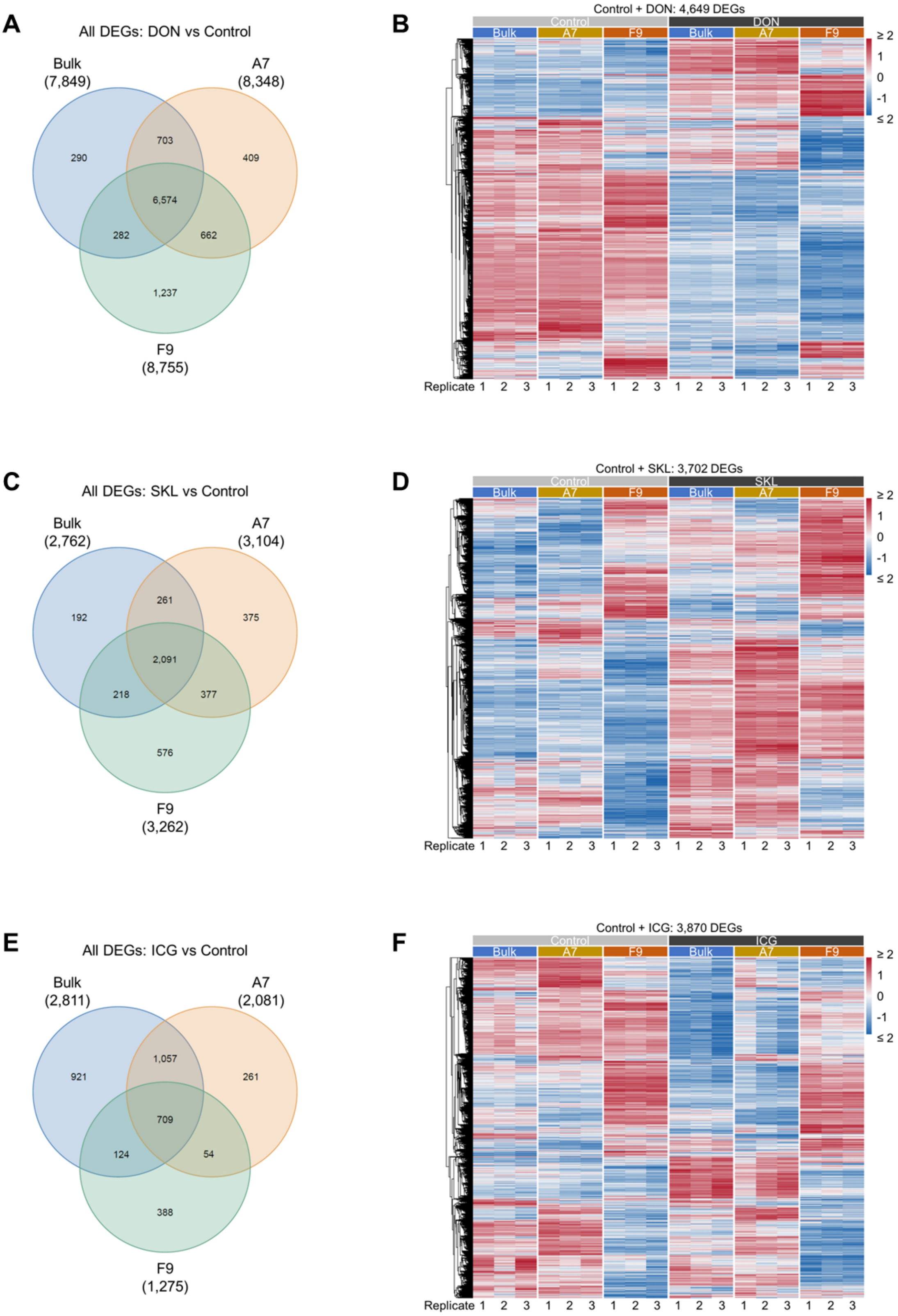

A
All DEGs: DON vs Control
Bulk (7,849)
A7 (8,348)
F9 (8,755)
290
703
409
6,574
282
662
1,237
B
Control + DON: 4,649 DEGs
Control
DON
Bulk A7 F9 Bulk A7 F9
≥ 2
1
0
-1
≤ 2
Replicate 1 2 3 1 2 3 1 2 3 1 2 3 1 2 3 1 2 3
C
All DEGs: SKL vs Control
Bulk (2,762)
A7 (3,104)
F9 (3,262)
192
261
375
2,091
218
377
576
D
Control + SKL: 3,702 DEGs
Control
SKL
Bulk A7 F9 Bulk A7 F9
≥ 2
1
0
-1
≤ 2
Replicate 1 2 3 1 2 3 1 2 3 1 2 3 1 2 3 1 2 3
E
All DEGs: ICG vs Control
Bulk (2,811)
A7 (2,081)
F9 (1,275)
921
1,057
261
709
124
54
388
F
Control + ICG: 3,870 DEGs
Control
ICG
Bulk A7 F9 Bulk A7 F9
≥ 2
1
0
-1
≤ 2
Replicate 1 2 3 1 2 3 1 2 3 1 2 3 1 2 3 1 2 3

**Figure S5. Differential gene expression and expression profiles following DON, SKL2001, and ICG-001 treatment.**

**(A, C, E)** Venn diagrams showing the overlap of differentially expressed genes (DEGs) between each drug-treated condition and its corresponding control condition in Bulk, A7, and F9 cell populations. **(A)** DON, **(C)** SKL2001, and **(E)** ICG-001 treatment. The numbers of DEGs and their overlaps are indicated.

**(B, D, F)** Heatmaps showing the expression profiles of DEGs identified following treatment with **(B)** DON, **(D)** SKL2001, or **(F)** ICG-001. Each column represents an individual biological replicate from the indicated cell population and treatment condition. Gene expression values are displayed as row-wise Z-scores.
