## Supplementary material for "Distinct epithelial properties and cellular responses among IPEC-J2 cell populations": Table S1

| Category | Feature | Description |
| --- | --- | --- |
| Cell | mask_area | Area of cell mask generated by Cellpose |
| | circumference | Circumference of cell mask |
| | circularity | Circularity of cell mask |
| | ax_major | Major axis of ellipse fitted to cell mask |
| | ax_minor | Minorr axis of ellipse fitted to cell mask |
| | aspect | Aspect ratio of ellipse fitted to cell mask (ax_major/ax_minor) |
| Nucleus/DNA | area_nuc | Area of DAPI-stained region |
| | circumference_nuc | Circumference of DAPI-stained region |
| | circularity_nuc | Circularity of DAPI-stained region |
| | ax_major_nuc | Major axis of ellipse fitted to DAPI-stained region |
| | ax_minor_nuc | Minorr axis of ellipse fitted to DAPI-stained region |
| | aspect_nuc | Aspect ratio of ellipse fitted to DAPI-stained region (ax_major_nuc/ax_minor_nuc) |
| | cv_nuc | Coefficient of variation (CV) of fluorescence intensity of DAPI-stained region (standard deviation/mean) |
| Actin | mean_actin | Mean fluorescence intensity of actin marker (phalloidin) signal |
| | cv_actin | Coefficient of variation (CV) of fluorescence intensity of actin marker (phalloidin) signal |
| ZO1 | area_ZO1 | Area of the region with ZO1 signal above threshold |
| | cv_ZO1 | Coefficient of variation (CV) of fluorescence intensity of ZO1 signal |
| | total_len_ZO1 | Total length of skeletonized ZO1 signal |
| | objects_num_ZO1 | Number of skeletonized ZO1 objects detected |
| | len_mean_ZO1 | Mean length of skeletonized ZO1 objects |
| | len_cv_ZO1 | Coefficient of variation (CV) of length of skeletonized ZO1 objects |
| Golgi | area_Golgi | Area of the region with Golgi marker (GM130) signal above threshold |
| | cv_Golgi | Coefficient of variation (CV) of fluorescence intensity of Golgi marker signal |
| | peaks_num_Golgi | Number of detected fluorescence intensity peaks (bright spots) of Golgi marker signal |
| | peaks_xy_std_Golgi | Standard deviation of the coordinates of the fluorescent intensity peak points of Golgi marker signal (average in the X-axis and Y-axis directions) |
| | peaks_cv_Golgi | Coefficient of variation (CV) of fluorescence intensity of detected fluorescence intensity peaks of Golgi marker signal |
| | dist_nuc_Golgi | Distance between the center of mass of the nucleus and the center of mass of the detected Golgi bright spots |
| | total_len_golgi | Total length of skeletonized Golgi signal |
| | objects_num_golgi | Number of skeletonized Golgi objects detected |
| | len_mean_golgi | Mean length of skeletonized Golgi objects |
| | len_cv_golgi | Coefficient of variation (CV) of length of skeletonized Golgi objects |
